# Model-based strain screening with a process-wide KPI

**DOI:** 10.64898/2026.11.30.770212

**Authors:** Okyanus Yazgin, Martin F. Luna, Peter Neubauer, Ernesto C. Martinez, M. Nicolas Cruz Bournazou

**Affiliations:** Chair of Bioprocess Engineering, Technische Universität Berlin, Berlin, Germany; INGAR (CONICET-UTN), Santa Fe, Argentina

**Keywords:** Strain screening, process-wide key performance indicator, bioprocess development, model-based design of experiments, decision-making

## Abstract

The rapid expansion of strain engineering capabilities has enabled the generation of large libraries of microbial strains, creating a need for efficient and information-rich screening strategies. Conventional high-throughput screening methods typically rely on reactor-level performance metrics and do not explicitly account for process-wide economics or uncertainty propagation to industrial-scale performance. In this work, we propose a telescopic strain screening framework that integrates process-wide economic evaluation with adaptive model-based design of experiments. The approach couples Thompson sampling with a KPI-driven model-based design of experiments methodology (1) to allocate limited experimental resources across candidate strains based on their probability of being optimal at the large-scale process. This enables telescopic decision-making at the system level, rather than relying on reactor-level proxies. The Thompson sampling-based allocation strategy is benchmarked against equal allocation and random allocation strategies. A sugarcane-to-ethanol biorefinery use case is studied, with internal rate of return as the target process-wide KPI. Results from *in silico* experiments demonstrate that Thompson sampling effectively balances exploration and exploitation by initially sampling broadly across strains and progressively concentrating resources on the most promising candidates. Compared to benchmark strategies, Thompson sampling achieves improved uncertainty reduction, and earlier identification of top-performing strains under limited experimental budgets. The results highlight the importance of integrating uncertainty-aware decision-making with process-wide objectives for efficient strain screening in bioprocess development.

## 1 Introduction

Advances in molecular and genetic engineering enable the rapid generation of large numbers of strains (2, 3). This, however, necessitates fast and efficient strain screening methodologies (4, 5). Parallel experimentation with high-throughput systems is a mandatory step towards accelerating bioprocess development, which has been showcased by many studies (6–8). Fully automated platforms (9–11) are particularly advantageous as they reduce experimental burden and maximize efficiency, while also improving data FAIRness (12).

Nevertheless, high-throughput experimentation alone does not guarantee efficiency without appropriate software to drive the design of experiments (DoE) campaigns. Conventional DoE strategies are not well suited to discovery and screening problems, as the required experimental budget increases drastically with the number of candidates. To address this, Thompson sampling and Bayesian optimization have been suggested as promising options to balance exploration and exploitation in chemical-space exploration (13), drug discovery (14), directed evolution (15), and strain screening (16).

Once the number of viable candidates has been narrowed, mini-bioreactor experiments allow for an “advanced screening” stage. In this stage, at the cost of reducing the throughput, the most promising candidates are selected based on quantitative strain phenotyping combined with performance under industrially relevant conditions (17). By this, we can learn the dynamic properties of the bioprocess which is necessary for process design, synthesis, and control. Furthermore, the reactor environment at industrial-scale is often very different from the lab-scale due to different physical and chemical stress factors. Hence, the selected strain should be robust against gradients in pressure, pH, temperature, and nutrient concentration (18, 19). There are a number of studies investigating strain screening from this perspective by using scale-down experiments (6, 8, 10, 20). Another study by Martens et al. (21) suggested using a multi-fidelity Bayesian optimization strategy to design experiments at different scales while optimizing process conditions and selecting strains at the same time. Povey et al. (22) used a screening system to select a small number of cell lines with multi-well plate experiments that have a high probability of being highly productive at the larger (10L) bioreactors.

Despite a better understanding of strain phenotype and bioprocess dynamics, strain screening is still commonly based on reactor-level performance metrics (e.g., titer or time-space yield), which may neglect information essential for process scale-up and commercial production. An important decision such as strain selection should not be based solely on reactor-level performance, but should instead consider the entire process, including the downstream bioprocessing steps (19, 23). For example, changes in fermentation temperature can alter economic performance not only through fermentation kinetics but also through process utility requirements (see Appendix A). This highlights the need for a techno-economic assessment of the proposed process to evaluate the overall process performance associated with each candidate strain. Such an evaluation captures the performance of the entire bioprocess by propagating strain-level characteristics through the process flowsheet to quantify their impact on downstream processing, energy requirements, equipment sizing, and overall economic performance. For instance, does higher productivity always mean higher profits? Comparing a strain with higher productivity but lower heat resistance, slower growth, or greater impurity production to a strain with lower productivity but superior other characteristics: which one is preferable? Is it more advantageous to have a higher rate, a higher titer or a higher yield? What is better for a more sustainable process? These are difficult questions to answer when considering only the aforementioned reactor-level key performance indicators (KPIs). In this direction, Konzock and Nielsen (24) emphasize that all three “TRY” metrics (titer, rate, and yield) are critical for techno-economic assessment and should be considered jointly, particularly because successful strain development ultimately requires process scale-up and the achievement of techno-economic targets such as competitive cost of goods sold. However, their literature survey reveals that many studies focus primarily on titer, often neglecting the broader techno-economic implications of rate and yield. Hence, a “telescopic” screening procedure is required, in which decisions are guided by process-wide KPIs. These could be financial KPIs derived from techno-economic assessment or sustainability KPIs from life-cycle assessment, both of which capture the performance of the entire process. For example, Nwokoagbara et al. (25) proposed the use of a Multi-Criteria Decision Analysis methodology to select microalgae strains for biodiesel production. Although only technical criteria such as specific growth rate, lipid content, fatty acid profile, and ease of harvesting were used, the authors also identified economic, social, and environmental criteria that could be incorporated into strain screening. Yu et al. (26) employed a mathematical model of a biodiesel production process to select the best microalgae strain and optimize the process design. They performed a techno-economic analysis using the process model and properties of different strains to rank them. Both studies relied on literature data for strain properties and did not rely on experiments to estimate the parameters. Tran et al. (27) engineered a yeast to develop strains achieving high titers. They selected the best-performing ones based on reactor-level KPIs (productivity and titer) by running characterization experiments at different scales. However, they performed techno-economic assessment and life-cycle assessment to compare the economic and environmental performance with fossil-fuel-based conventional production.

In order to tackle both challenges, namely resource allocation and “telescopic” strain selection, we propose to combine Thompson sampling with a KPI-based design of experiments methodology (1). To the best of our knowledge, this study is the first one to suggest such a “telescopic” strain screening approach. Our proposed strategy utilizes Thompson sampling to iteratively allocate the experimental budget (number of bioreactors) to the strains by ranking them based on their probability of being the best-performing one at the intended industrial scale. Thompson sampling was benchmarked against equal and random allocation methods. After the allocation is determined by each method, the KPI-based model-based Design of Experiments (mbDoE) methodology is employed for each strain with the allocated budget. As a proof of concept, we use the use case as described in (1). Specifically, a sugarcane-to-ethanol biorefinery is considered, with the internal rate of return (IRR) as the target KPI.

## 2 Methodology

### A. KPI-based mbDoE framework

The KPI-based mbDoE framework combines process optimization with mbDoE. Only a concise summary of the framework and its associated use case is provided here, as they have been described in detail previously (1).

The process model is optimized to maximize the expected KPI (i.e., IRR), while experimental conditions are selected to reduce uncertainty in the predicted KPI (i.e., IRR). The selected experimental design is then executed and the resulting data are used to update model parameter estimates. The optimization problems are formulated as below for mbDoE (1) and process optimization (2):

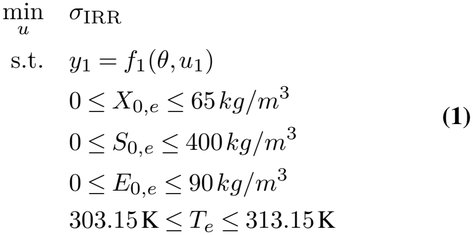

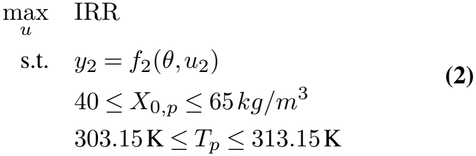

where *σ*_*IRR*_ is the SD of the IRR, *f*_1_ represents the experimental model, *f*_2_ represents the process model, *θ* denotes the model parameters, *u*_1_ denotes the vector of experimental decision variables across all reactors, and *u*_2_ denotes the process decision variables. For each experimental reactor, the decision variables comprise the initial biomass concentration (*X*_0,*e*_), initial substrate concentration (*S*_0,*e*_), initial ethanol concentration (*E*_0,*e*_), and reactor temperature (*T*_*e*_). The process decision variables consist of the initial biomass concentration (*X*_0,*p*_) and temperature (*T*_*p*_).Four independent bioreactors are operated in parallel and may be assigned different operating conditions. For reactor *r*, the experimental decision vector is defined as

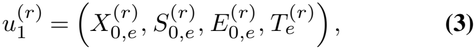

and the complete experimental design vector is given by

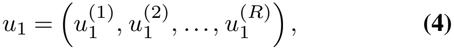

where *R* = 4 is the number of parallel experimental reactors.

Process operating conditions are explored using Bayesian optimization (pyGPGO (28)) to identify the design that maximizes the expected IRR. This information is used during the next step, which is mbDoE. Different experimental conditions are evaluated through simulation and the corresponding model outputs are used for uncertainty quantification. Both, uncertainty quantification and parameter estimation, are done using Bayesian inference (VBA toolbox (29)). The inferred parameter uncertainty is then propagated through the biorefinery model using Monte Carlo sampling to estimate the uncertainty in the IRR estimation. All uncertainty propagation analyses are performed at the process operating point identified during process optimization.

Following convergence, the selected experimental design is evaluated using an *in silico* experiment. The generated data is then used to update the posterior distributions of model parameters. Afterwards, Monte Carlo simulations are performed to propagate model uncertainty into KPI estimation by sampling from the parameter distributions and running the process at the best process design obtained with process optimization.

Since uncertainty is propagated by repeatedly evaluating the underlying kinetic model across the sampled parameter space, the predictive capability of the framework depends on the validity of the kinetic model over the operating region of interest. Although a semi-empirical kinetic model is employed in this study, the proposed framework is model-agnostic and can readily incorporate alternative kinetic formulations, including mechanistic, thermodynamically constrained, or hybrid models, whenever greater physical realism or extrapolation capability is required.

The key advantage of the KPI-based mbDoE framework is that experimental conditions are defined depending on their expected impact in reducing the KPI uncertainty. As a result, the framework prioritizes experiments that are most informative for selectively reducing the model uncertainty aiming at improving the KPI estimation, rather than treating all parameter uncertainties as equally important. Figures 1 and 2 provide schematics of the strain screening workflows, including the KPI-based mbDoE steps.

**Fig. 1.**
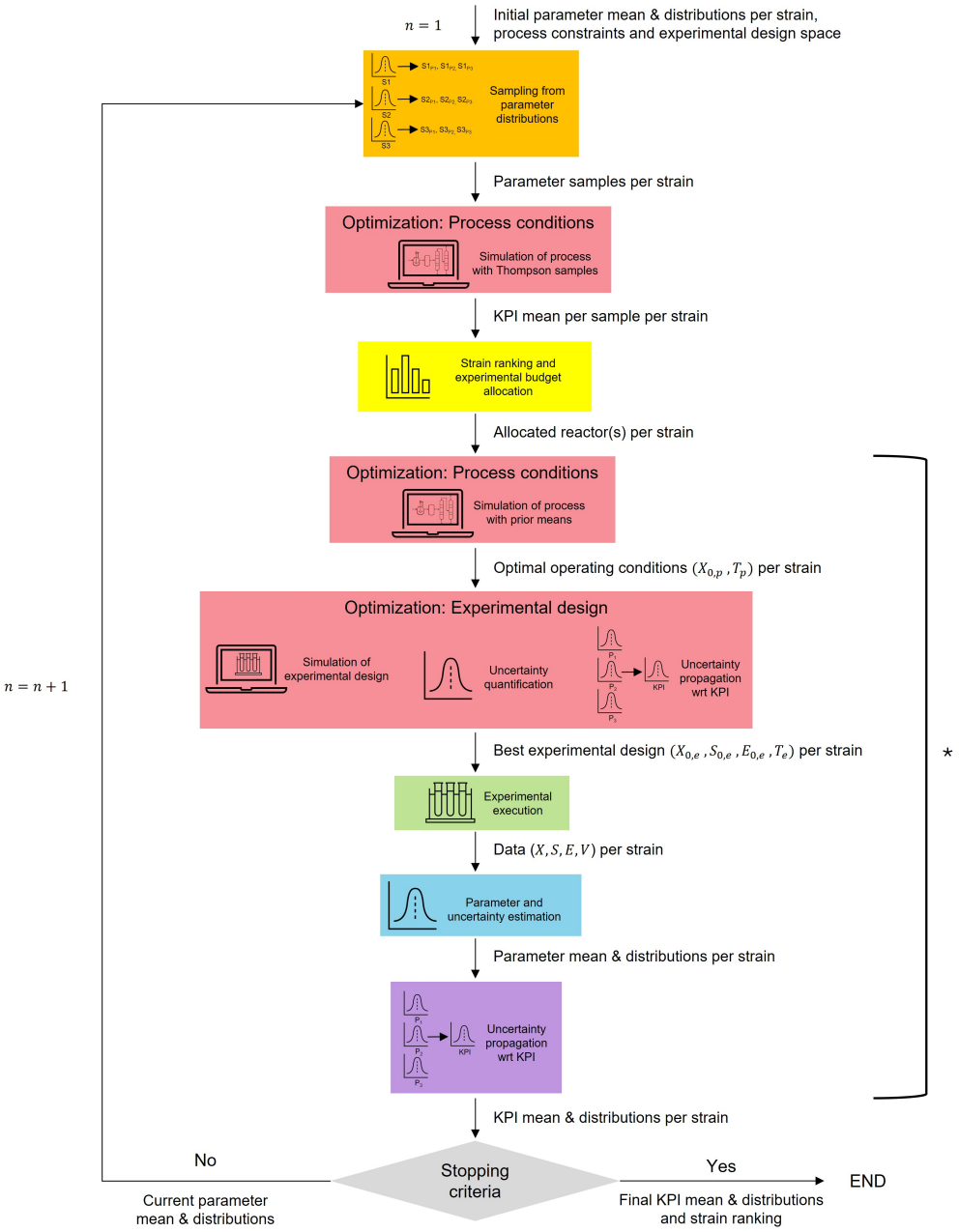
The proposed strain screening workflow with the Thompson sampling-based allocation strategy. It is composed of 6 different types of nodes: sampling from parameter distributions (orange), process and experimental design optimization (red), ranking and allocation (yellow), experimental execution (green), parameter and uncertainty estimation (blue), and uncertainty propagation (purple). *The KPI-based mbDoE framework is executed in parallel for each strain.

**Fig. 2.**
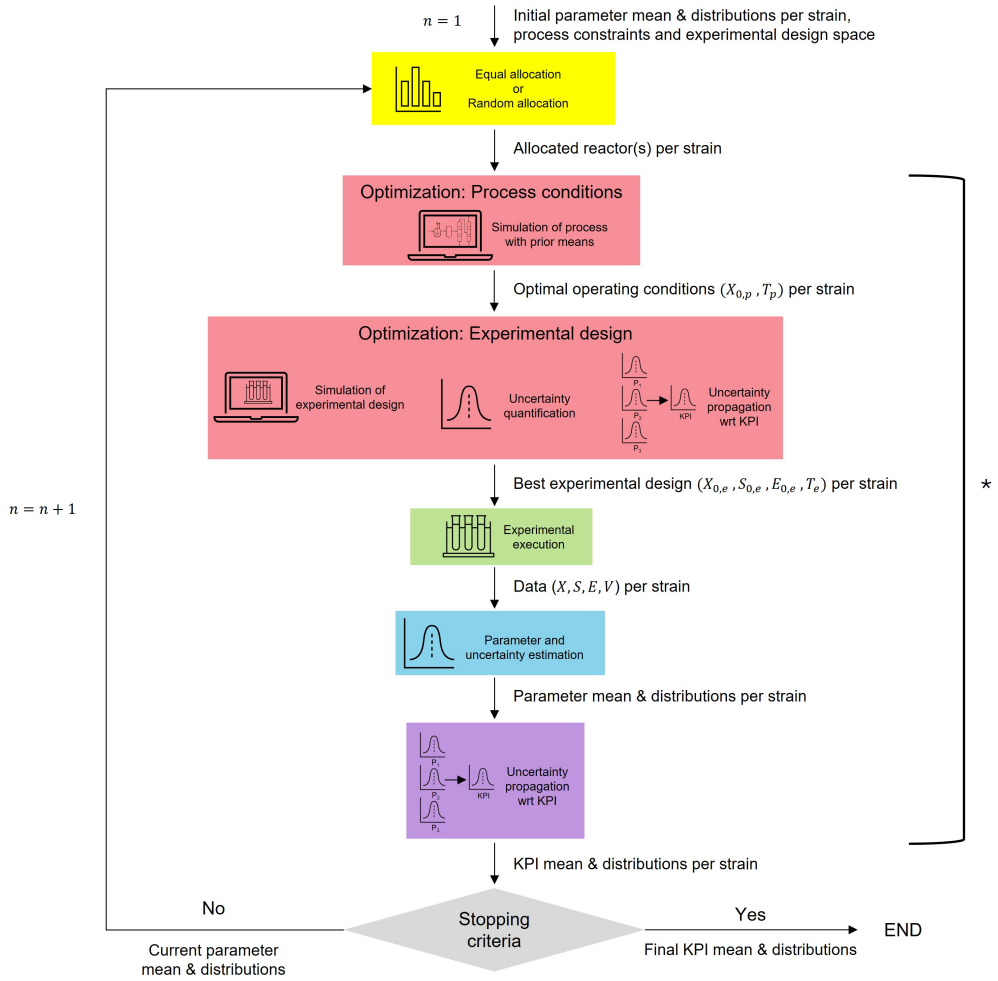
The benchmark strain screening workflow with the equal or random allocation strategies. It is composed of 5 different types of nodes: allocation (yellow), process and experimental design optimization (red), experimental execution (green), parameter and uncertainty estimation (blue), and uncertainty propagation (purple). *The KPI-based mbDoE framework is executed in parallel for each strain.

### B. Use case

#### B.1. Experiments

Simulated experiments are based on the yeast fermentation model of Rivera et al. (30), which is used both for *in silico* experimental data generation and for mbDoE and parameter estimation. Temperature-dependent growth and ethanol formation kinetics are incorporated through additional temperature response functions (see Appendix B). Each experiment in a screening campaign consists of four parallel batch fermentations operated for 9 h, with measurements collected at eight equally spaced reactor sampling times. Each independent bioreactor can be assigned a different experimental design. Biomass, glucose, and ethanol concentrations are recorded throughout the experiment.

During mbDoE and parameter estimation, model predictions are generated using prior parameter means and noise-free measurements. For validation of the selected experimental design, synthetic observations are generated using the true parameter values and corrupted with measurement noise according to:

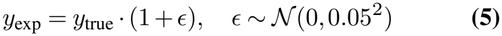

The noise model corresponds to a relative measurement error of 5%, representing typical experimental variability.

#### B.2. Large-scale process

The large-scale process considered in this study is based on a sugarcane biorefinery model available in BioSTEAM’s Bioindustrial-Park repository (31). The default fermentation unit was replaced with the kinetic model used for both *in silico* experimental data generation and simulations (Appendix B). Minor modifications were also introduced to allow direct specification of the initial biomass concentration (*X*_0,*P*_).

#### B.3. Key performance indicator

The KPI used throughout this study is the IRR, which is calculated from the techno-economic assessment of the biorefinery model. It is an important metric for assessing the economic viability of a project. A Minimum Acceptable Rate of Return (MARR) of 11% is assumed.

### C. Strains and the experimental budget

The 20 candidate strains are generated using the kinetic model described in Appendix B with variations in the model parameters. This is done by uniform sampling within a *±*20% range of the base parameter values (see Algorithm 1). The obtained parameter values are considered to be the “true” parameter sets for each candidate, which are unknown during the test of method.

#### Algorithm 1

Strain parameter generation

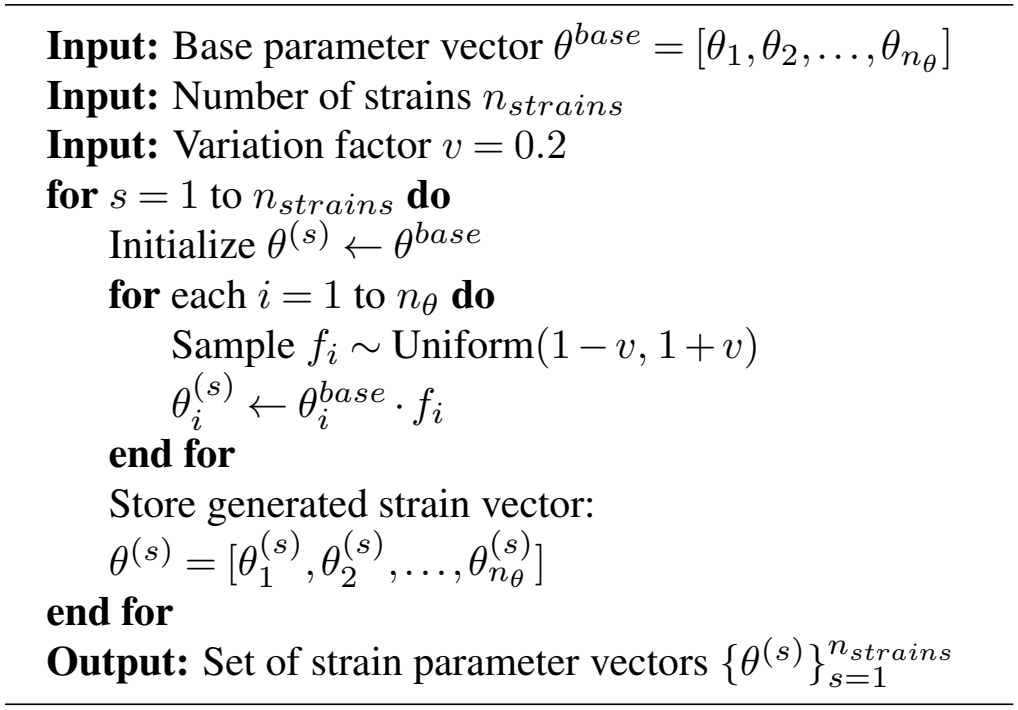

It is worth noting that today, hundreds of strains can be rapidly generated and have to be screened. An implication of a large number of strains is a relatively limited experimental budget. It may be possible to have as many reactors as strains when working with a small number of strains using well plates or minibioreactors. Hence, we can test all of the strains in parallel at the same time. However, as the number of strains increases and we go from well plates to parallel benchtop-bioreactors, it becomes infeasible to have the same number of reactors as the number of strains and run a single experiment with all of the candidates. Therefore, 4 bioreactors per experiment is used as the experimental budget during each iteration of the screening campaign, in contrast to the 20 strains.

### D. Parameter distributions of the candidate strains

For the first iteration, when there are no estimates for the model parameters of the candidate strains, the prior parameter distributions are set equal for all of the strains using the original model parameters values with a SD of 40%. The parameter distributions are always maintained in log space to ensure that no negative parameter values are generated during sampling.

A high number of candidates may render it infeasible to define an individual prior distribution for each strain, and this assumption is adopted here, although only 20 strains are considered as a proof of concept. Also, if specific expert knowledge is available about different strains, it is encouraged to exploit this information and have custom distributions for the strains for faster and more efficient strain screening.

### E. Proposed allocation strategy

The problem of strain screening is can be formulated similarly to the multi-armed bandit problem, where an agent seeks to maximize cumulative rewards by sequentially selecting among different options (32). Thompson sampling is a popular algorithm for such problems because it naturally balances exploration (testing less-characterized candidates) and exploitation (allocating more experiments to promising candidates). In our framework, Thompson sampling allocates the experimental budget to each candidate in proportion to the estimated probability that the candidate is the best-performing one. As information is collected, these probabilities are updated, allowing Thompson sampling to progressively shift from exploration toward exploitation. Numerous bioprocess development studies have suggested Thompson sampling as a method to efficiently design experiments for strain screening (16, 33), directed evolution (15), media optimization (34), and process optimization (12). However, the metrics used to rank candidates in previous studies have typically been limited to reactor-level KPIs.

From the process development perspective, it is beneficial to allocate experimental resources and design experiments using a process-wide KPI, such as the IRR, which captures the performance of the entire bioprocess, including upstream and downstream operations, as well as associated economic trade-offs. In this way, variations in key fermentation metrics such as titer, rate, yield and space-time yield are propagated through the process model and evaluated in terms of their impact on the overall process economics.

Parameter distributions of the strains are sampled, and process optimization is performed using the large-scale process flowsheet model. The optimization problem is identical to that used in the KPI-based mbDoE framework (see Equation 2). A strain is counted as the winner when process optimization using its sampled parameters yields the best KPI value (in this case, the highest IRR) among all the strains in that set of samples. Once the Thompson sampling budget has been exhausted (24 samples per strain per iteration), each strain is assigned a probability of being the best, computed as the ratio of the number of wins to the number of draws. The experimental budget is then allocated to each strain in proportion to its probability of being the best performer at the large-scale process. Algorithm 2 summarizes the Thompson sampling-based allocation strategy.

#### Algorithm 2

Thompson sampling for bioreactor allocation using a process-wide KPI

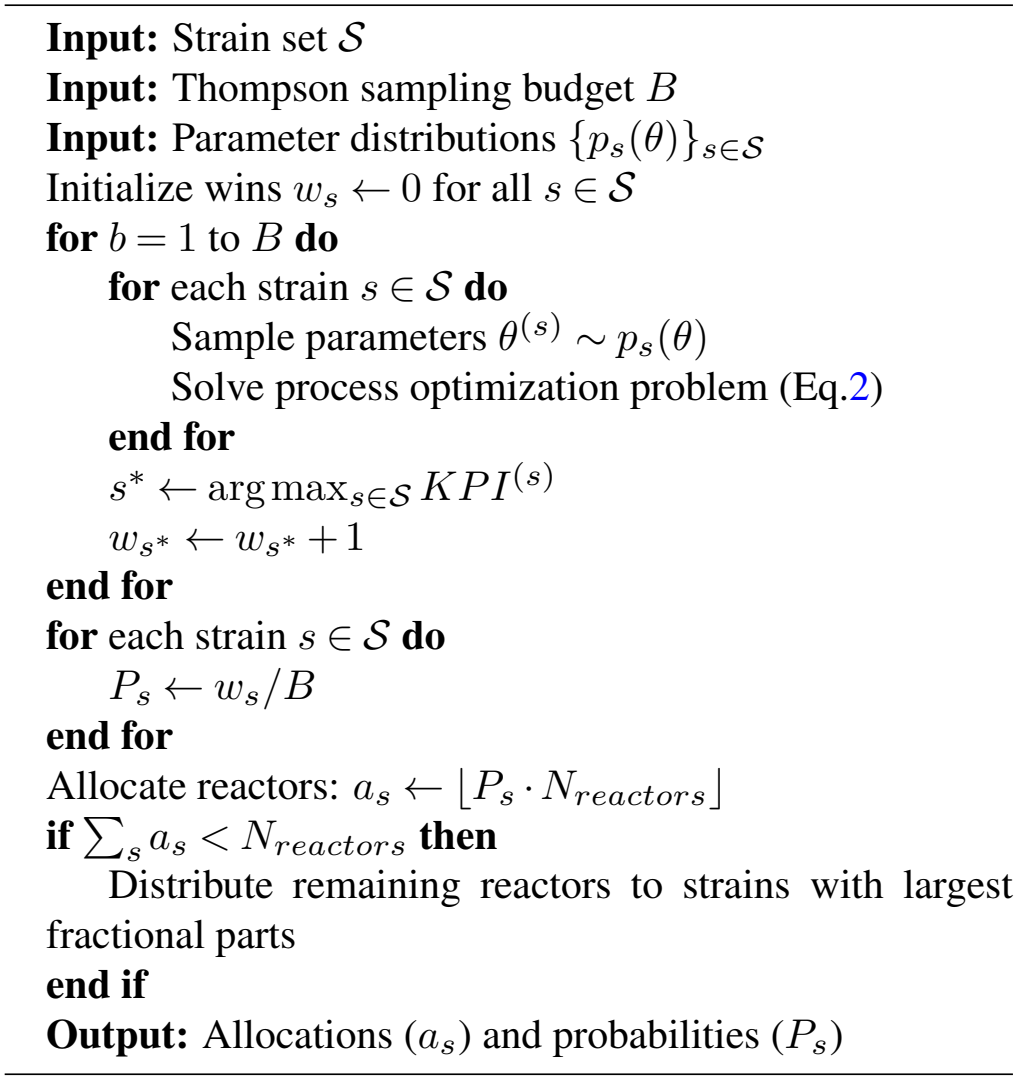

Figure 1 represents the complete workflow including the KPI-based mbDoE strategy. The Thompson sampling and KPI-based mbDoE steps were parallelized to improve computational efficiency during repeated strain evaluation and process optimization. After each experiment, the prior parameter distributions of the respective strains are updated to posterior distributions. Then, Thompson sampling is repeated to reallocate the bioreactors until a stopping criterion is met. In this study, the stopping criterion is a fixed number of iterations (*n* = 10). Other stopping criteria could be used instead, such as ensuring there is a probability that the best-performing strain will achieve a minimum KPI value (e.g., exceeding a specified MARR threshold).

### F. Benchmark allocation strategies

#### F.1. Equal

In conventional screening strategies, no distinction is made between candidates, and they all receive the same allocation. Hence, as a benchmark, we use an equal allocation strategy that allocates an identical number of bioreactors to each strain. As there are 20 strains and the experimental budget is 4 bioreactors per experiment, the allocation corresponds to one bioreactor per strain, executed sequentially in blocks of four.

#### F.2. Random

Random allocation is implemented via multinomial sampling with uniform probabilities, serving as an unbiased, non-adaptive baseline. Figure 2 illustrates the complete strain screening workflow using equal or random allocation methods.

### G. Consistency and reproducibility of the results

Experimental execution (represented in this study by *in silico* data generation), Thompson sampling, and random allocation all involve stochastic elements. Experimental execution introduces multiplicative measurement noise into the simulated data, Thompson sampling relies on random sampling from parameter distributions, whereas random allocation assigns reactors to strains through random sampling. To ensure computational reproducibility, a random seed is specified before each stochastic step. The complete code is available in the repository (https://git.tu-berlin.de/bvt-htbd/public/yazgin_2026_kpi_screening) and can be executed using the same settings to reproduce the results.

All results shown in Section 3, except Figure 4 and Table 1, represent averages over 10 independent screening campaigns, each consisting of 10 iterations of the workflows. A workflow iteration comprises experimental budget allocation followed by mbDoE and execution. One experiment is performed per iteration using the available experimental budget of 4 bioreactors. To evaluate the consistency of the proposed strain screening framework, a different random seed is assigned to each independent screening campaign.

**Table 1.** Frequency of appearance of strains in the top two predicted strains across 10 independent screening campaigns for different allocation strategies.

| **Strain** | **Thompson sampling** | **Equal** | **Random** |
|---|---|---|---|
| S18 | 10 | 7 | 8 |
| S2 | 9 | 8 | 6 |
| S6 | 1 | 4 | 3 |
| S15 | 0 | 1 | 0 |
| S14 | 0 | 0 | 1 |
| S5 | 0 | 0 | 1 |
| S9 | 0 | 0 | 1 |

## 3 Results and discussion

### A. Probability and allocation

The Thompson sampling-based strategy allocates the bioreactors in proportion to the probability of each strain being the best-performing one, considering the performance of the entire large-scale process via the chosen KPI (i.e., IRR). As shown in Figure 3, the probabilities of being best for different strains are not well differentiated during the first five iterations, and the highest average probabilities are around 0.1. In the presented use case, at iteration one, the prior parameter distributions are identical for all strains and significantly wide with 40% SD (see section D). Hence, no discrimination is possible before the parameter distributions respective to each strain have been updated at least once. After approximately five iterations in a given screening campaign, a transition towards more exploitation is observed. The most promising candidates are tested with higher frequency and the uncertainty on their performance is reduced (based on the selected KPI). From iteration 5 onwards the probability of being the best is largely shared between the top two strains (strains 2 and 18). As a result, these strains receive far higher resource allocation (see Figure 5). It is worth mentioning, that the mbDoE is also considered to be optimal since it focuses on the parameters that most influence the KPI metric (see Section A).

**Fig. 3.**
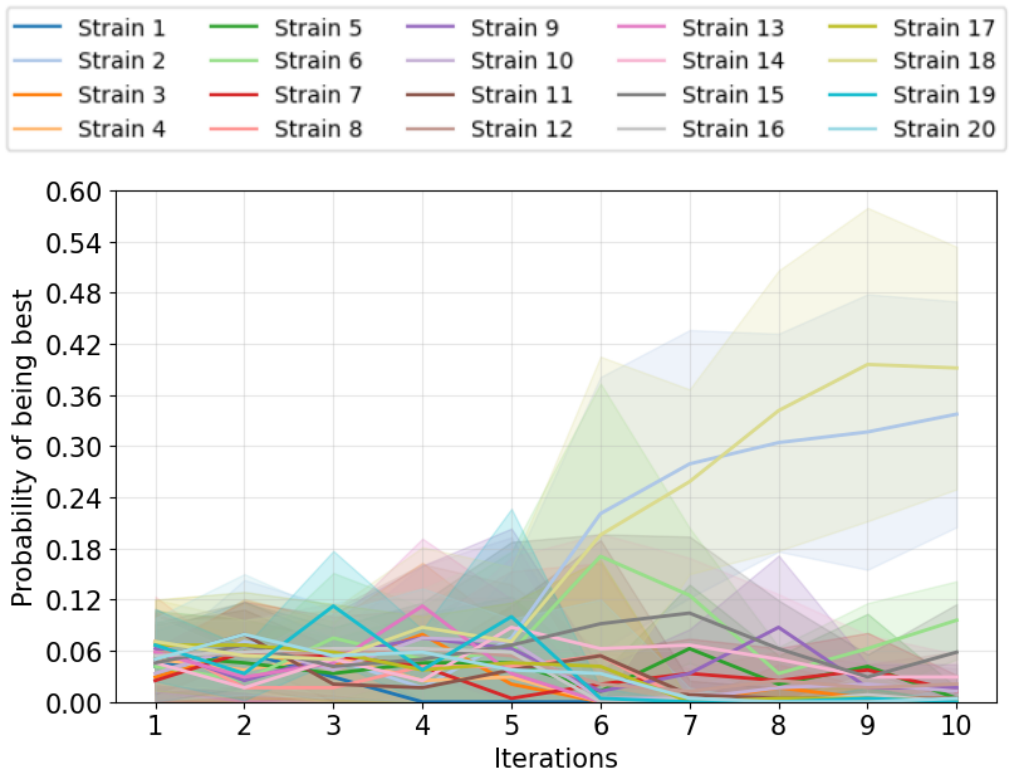
Average probabilities of being the best strain per iteration computed by Thompson sampling-based allocation strategy. Values are averaged across 10 independent screening campaigns; shaded regions indicate *±*1*σ* across campaigns.

**Fig. 4.**
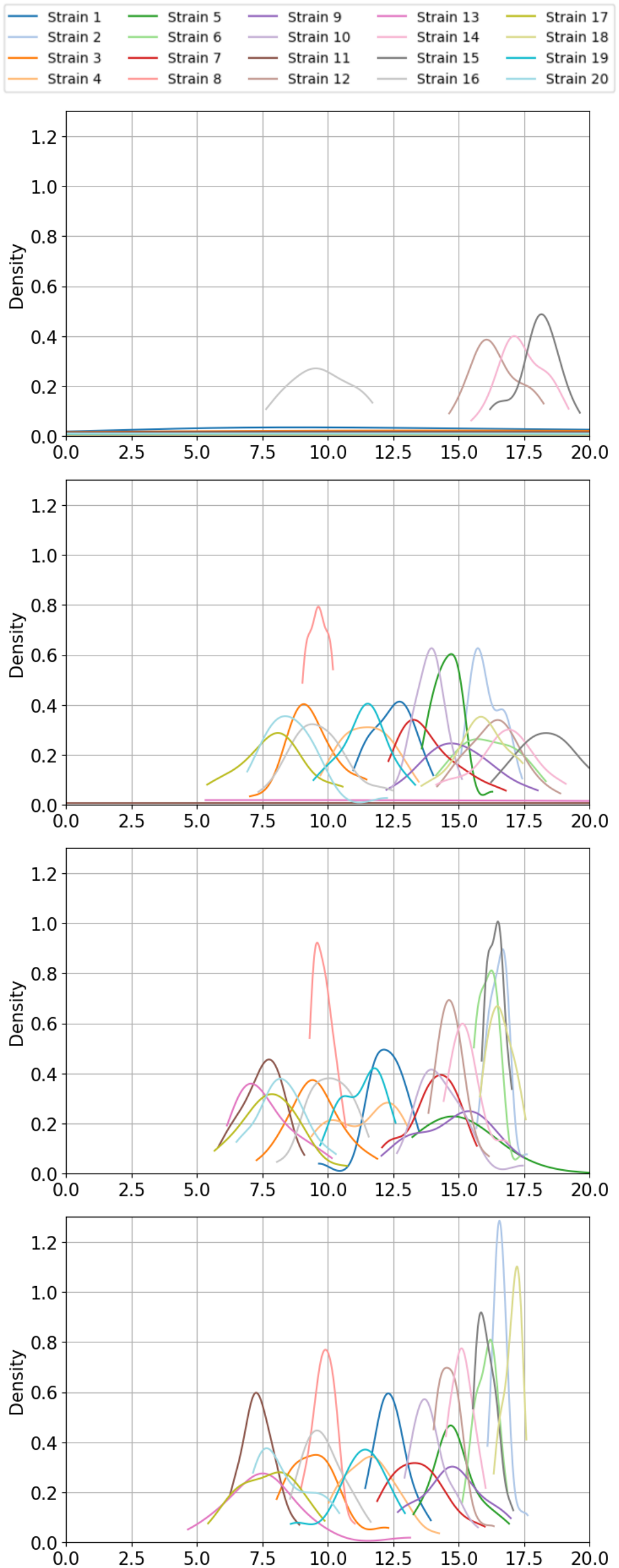
KDE plots of KPI distributions generated from 24 Thompson samples in a screening campaign at iterations 1, 5, 7, and 10 (from top to bottom). For visualization purposes, only the KPI range between 0 and 20 is shown; some distributions extend beyond these limits, particularly during the early iterations when uncertainty is highest.

**Fig. 5.**
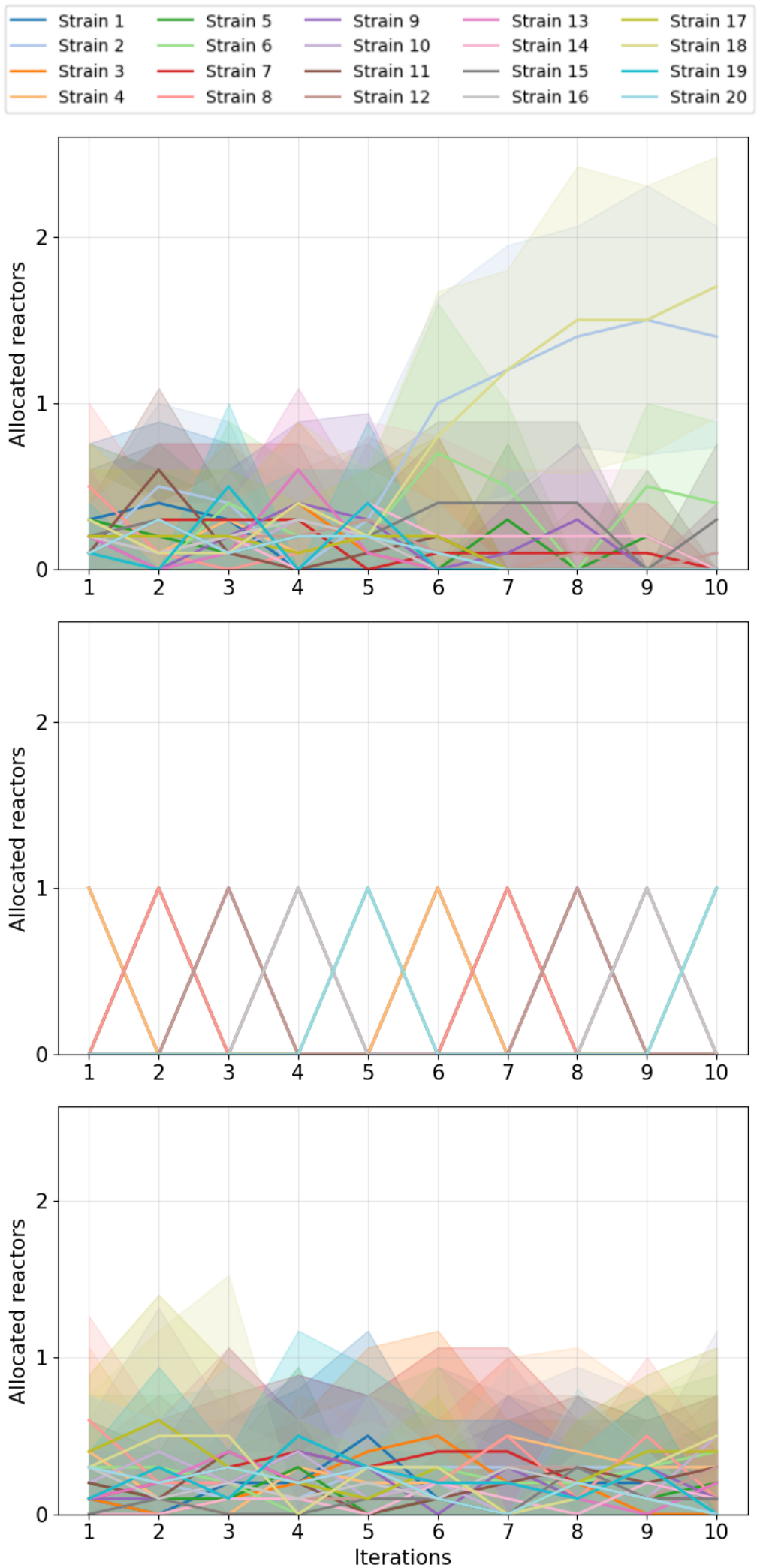
Average experimental budget (bioreactor) allocation per iteration using the Thompson sampling-based (top), equal (middle) and random (bottom) strategies. Values are averaged across 10 independent screening campaigns; shaded regions indicate *±*1*σ* across campaigns.

To further illustrate the exploration-to-exploitation transition, Figure 4 shows the KPI distributions generated from 24 Thompson samples for selected iterations in a screening campaign. The kernel density estimate (KDE) curves provide a smoothed representation of the uncertainty associated with each strain’s KPIs. During the initial iterations, the KPI distributions are broad and strongly overlapping due to the large uncertainty of the prior parameter distributions. This results in similar probabilities of a strain being the best performer. As more experimental data is collected, the distributions progressively shrink and begin to separate from each other. From iterations 5-6 onwards, distinct peaks start to emerge for several promising strains, indicating increased confidence in their expected KPI values. This trend becomes more pronounced by iterations 7-10, where the leading strains exhibit differentiated KPI distributions.

The evolution of these KPI distributions is directly reflected in the exploration-to-exploitation behaviour of Thompson sampling, as can be seen in Figure 5. Until iteration 5, Thompson sampling explores by testing different candidates to learn more about the phenotype of each strain. Afterwards, it transitions to exploitation by allocating more resources to promising candidates in order to collect additional data and confirm expectations about the performance of the estimated best strains, thereby reducing uncertainty in their performance estimates. From iteration 5 onwards, the two best strains (strains 2 and 18) receive the majority of the allocation, followed by strains 6 and 15, which are the third and fourth best. In contrast, equal and random allocation strategies lack an adaptive structure. The equal strategy allocates the bioreactors in a fixed cyclic fashion whereas, the random strategy allocates reactors randomly and without adaptation. After 10 iterations, the Thompson sampling-based allocation strategy allocates most reactors cumulatively to strains with higher probabilities of being the best (Figure 6). On average, the top four strains (Strains 2, 6, 15 and 18) receive more than half of the total reactor allocation (over 20 out of 40 bioreactors). Specifically, the top two strains receive significantly more allocation than any others, with an average total allocation of 16 reactors. In contrast, the equal allocation strategy allocates 2 reactors per strain after 10 iterations without differentiation, resulting in an inefficient use of resources. The top two strains get only 4 reactors in total. The random strategy also yields similar outcomes due to its unbiased nature, allocating not more than 4 bioreactors to the top two strains on average.

**Fig. 6.**
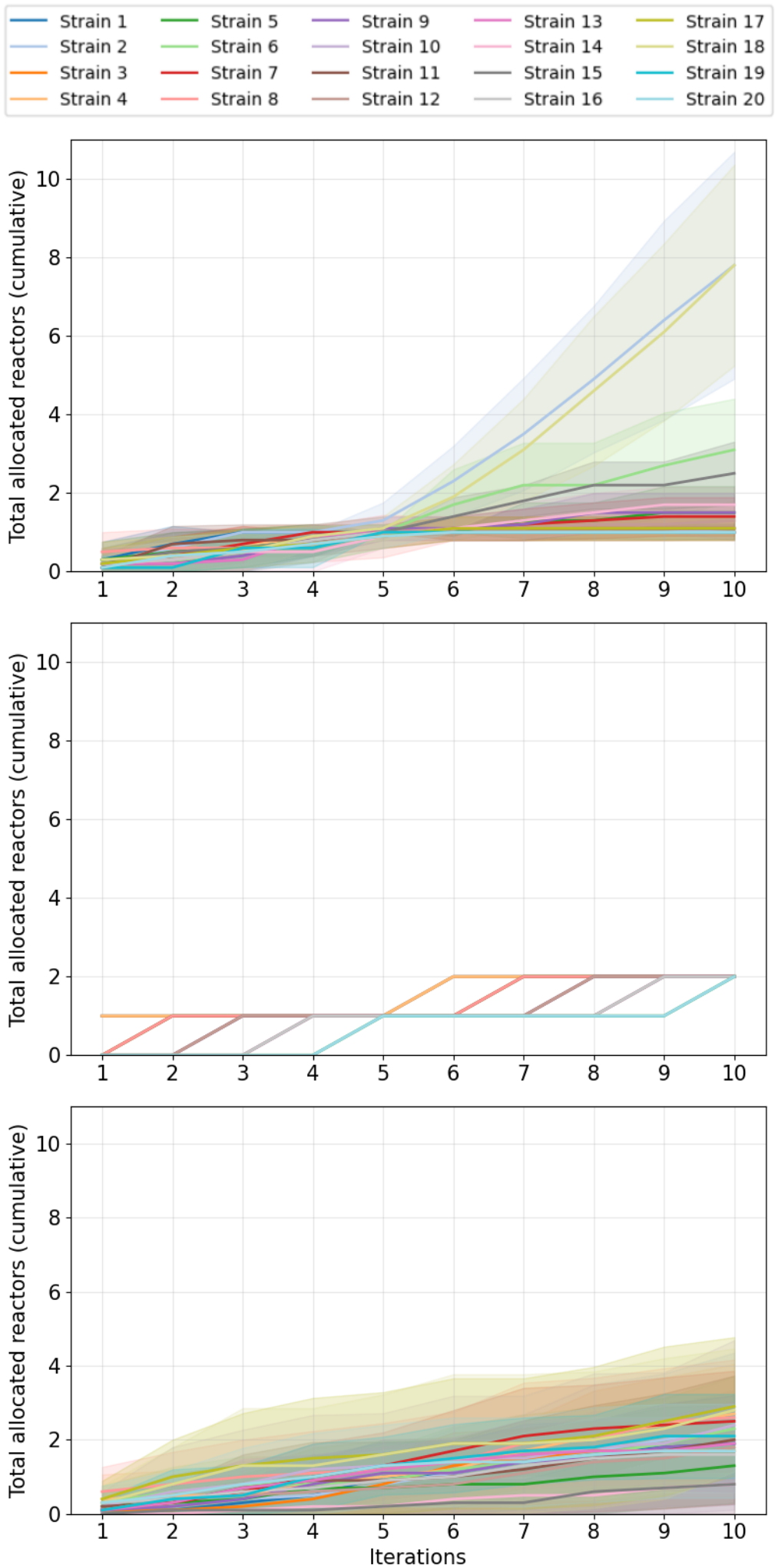
Average cumulative experimental budget (bioreactor) allocation per iteration using the Thompson sampling-based (top), equal (middle) and random (bottom) strategies. Values are averaged across 10 independent screening campaigns; shaded regions indicate *±*1*σ* across campaigns.

### B. KPI predictions

It is clear from Figure 7 that substantial uncertainty reduction can be achieved even under limited experimental budgets. This observation is consistent with the findings of (1), where the effectiveness of KPI-based mb-DoE was investigated in detail. Although the equal allocation strategy allocates only two reactors per strain over 10 iterations, IRR predictions are relatively accurate, and the uncertainty is highly reduced compared to predictions solely based on the initial prior knowledge. Uncertainty propagation of the initial prior parameter distribution through the large-scale process model, using the same settings as the KPI-based mb-DoE framework and the optimum process conditions determined for the base model parameters, yields a highly dispersed and negatively skewed IRR distribution. The resulting distribution has a mean of −19.2 %, an SD of 85.6 %, and a median of 10.2 %. This result highlights the inherent significant uncertainty associated with the initial prior knowledge and illustrates the effectiveness of the KPI-based mb-DoE framework. However, with the equal allocation strategy, the uncertainty of the top two strains still remains relatively high to enable a confident and well-informed decision (see Figure 8). Furthermore, the experimental resources are “wasted” for the strains which have low probability of performing good at the large-scale process. The random strategy does not exhibit a clear uncertainty reduction pattern, unlike the equal and Thompson sampling-based allocation strategies. This is rather expected, as the random strategy is stochastic like the Thompson sampling-based strategy but non-adaptive, and unbiased like the equal strategy but inconsistent in resource allocation.

**Fig. 7.**
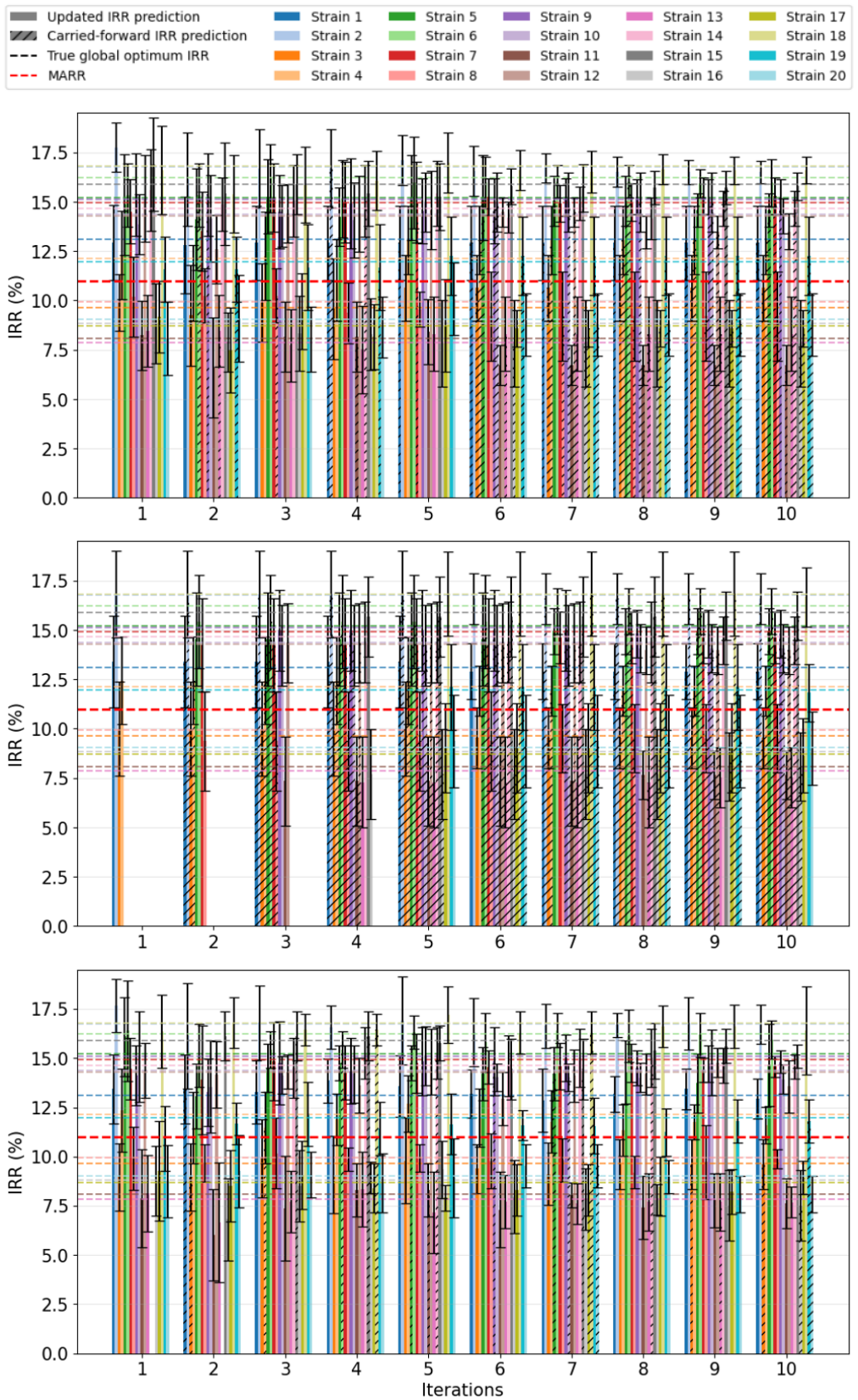
Average KPI (i.e., IRR) predictions per iteration using the Thompson sampling-based (top), equal (middle) and random (bottom) allocation strategies. Values are averaged across 10 independent screening campaigns; error bars show *±*2*σ*, combining both within-campaign uncertainty and variability across screening campaigns. For each iteration, averages are computed using only campaigns in which the strain received at least one reactor allocation. When no allocation occurs for a strain in any campaign, the prediction from the previous iteration is carried forward and indicated by hatched bars.

**Fig. 8.**
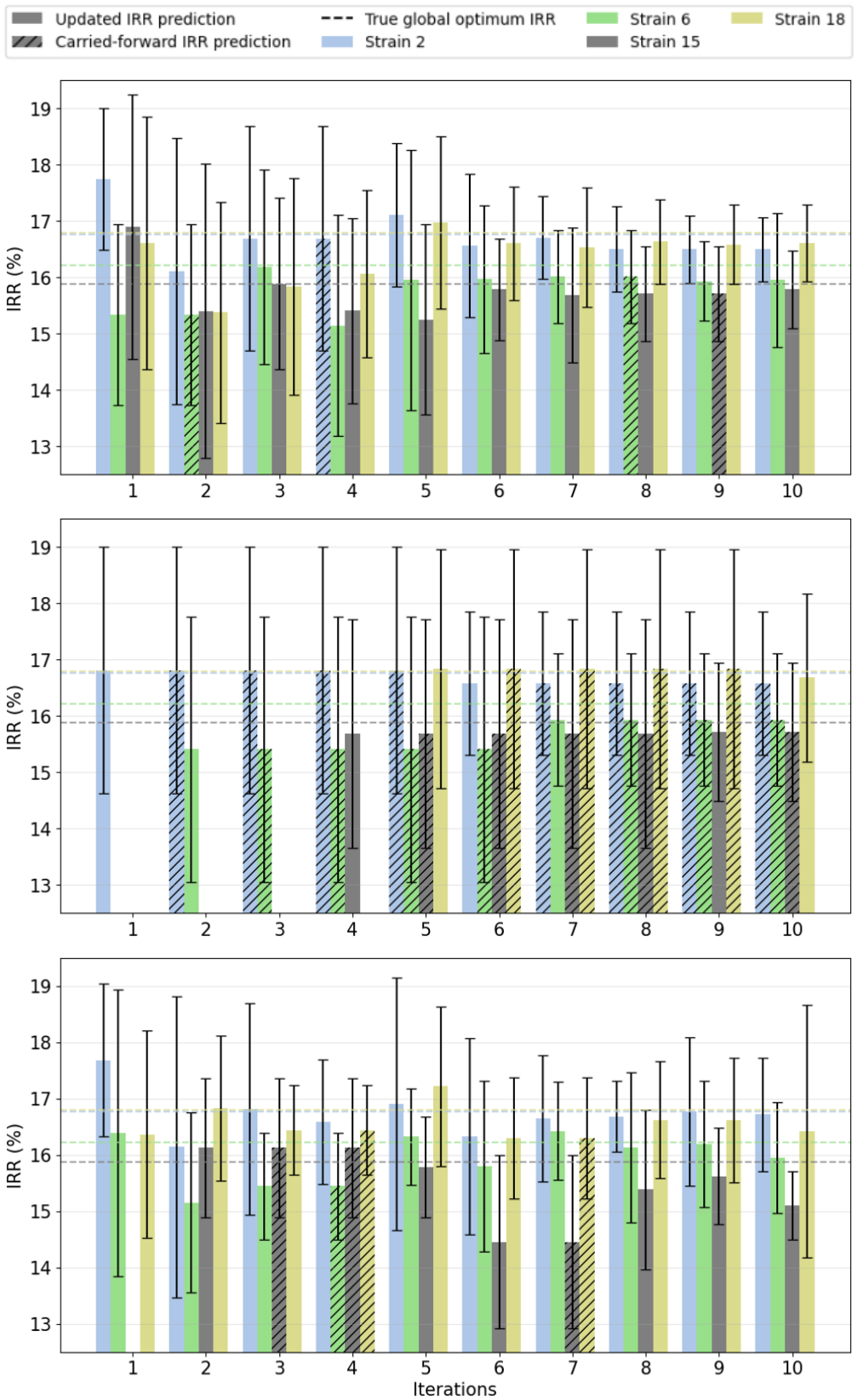
Average KPI (i.e., IRR) predictions per iteration using the Thompson sampling-based (top), equal (middle) and random (bottom) allocation strategies for the best four strains. Values are averaged across 10 independent screening campaigns; error bars show *±*2*σ*, combining both within-campaign uncertainty and variability across screening campaigns. For each iteration, averages are computed using only campaigns in which the strain received at least one reactor allocation. When no allocation occurs for a strain in any campaign, the prediction from the previous iteration is carried forward and indicated by hatched bars.

Due to its stochastic exploration mechanism, Thompson sampling initially evaluates a diverse set of strains, similar to the random strategy. This is highly different from the fixed cyclic behaviour of the equal allocation strategy. As information accumulates, Thompson sampling naturally shifts toward exploitation, focusing experimental effort on strains with the highest probability of being the best. This results in an effective allocation of data generation resources (bioreactors). Following iteration 5, the number of strains which are experimentally tried drops and the allocation is directed to the most promising candidates.

The benefit of propagating uncertainty from kinetic parameters to process-wide KPIs is particularly evident when interpreting KPI predictions relative to a decision threshold, such as the MARR (see Figure 7). Therefore, the proposed framework provides more than a ranking of candidate strains; it also enables the assessment of whether a strain is likely to meet the economic performance requirements of the process. Thompson sampling identifies high-performing strains during the initial iterations and then consistently allocates more experimental resources to promising candidates than benchmark allocation strategies. Figure 8 shows how the KPI predictions of the top strains converge more quickly with Thompson sampling. The two best-performing strains can be identified with high confidence within 7 to 8 iterations. Conversely, KPI predictions remain highly uncertain under the equal allocation strategy. While the random strategy performs better during certain iterations, it does not provide consistent uncertainty reduction compared to the equal allocation strategy.

Table 1 shows the frequency with which strains appeared in the top two predicted positions across 10 independent screening campaigns. The results confirm that Thompson sampling consistently identifies the best-performing strains. Specifically, it correctly identified the top-performing strain (strain 18) in all ten campaigns and the second-best strain (strain 2) in nine out of ten campaigns. By contrast, the equal allocation strategy identified strain 18 in seven out of ten campaigns, while random allocation identified it in eight out of ten campaigns. For the second-best strain (strain 2), the equal allocation and random allocation strategies achieved correct identification frequencies of eight and six campaigns out of ten, respectively. The detailed results of each independent screening campaign are reported in Appendix C.

Thompson sampling outperforms the benchmark allocation strategies due to its ability to couple uncertainty-aware candidate ranking with adaptive resource allocation. By continuously updating the probability of each strain being optimal at the process level, Thompson sampling prioritizes information gain where it will have the greatest impact on decision-making, rather than distributing experimental effort equally or randomly. The proposed framework combines this adaptive (TS-based) allocation strategy with KPI-driven mbDoE, which focuses parameter estimation efforts on the parameters that have the greatest influence on process-wide performance. This enables the rapid reduction of uncertainty in economically relevant metrics, rather than merely improving reactor-level indicators. Overall, combining KPI-driven mbDoE with Thompson sampling-based allocation provides a systematic and efficient approach to strain screening within limited experimental budgets, targeting process-wide performance and associated uncertainty directly.

## 4. Conclusions

This study presents a telescopic strain screening framework that integrates Thompson sampling with KPI-driven mbDoE. This framework uses process-wide economic performance as the selection criterion to guide strain screening. Unlike conventional approaches that rely solely on reactor-level performance indicators, the proposed method explicitly considers interactions across the entire large-scale process via a technoeconomic KPI (i.e., IRR). This enables more informed and system-level decision-making.

Furthermore, it is demonstrated that by including an allocation of bioreactors using Thompson sampling we obtain an effective mechanism for adaptive allocation of experimental resources, combining the ranking of candidate strains according to their level of uncertainty with the redistribution of resources in an iterative manner. This enables a smooth transition from exploration to exploitation, with experimental effort progressively concentrated on strains with the greatest potential for optimal process performance. Combining it with KPI-driven mbDoE further enhances performance by prioritizing parameter estimation that directly impacts process-wide uncertainty.

Benchmark comparisons with equal and random allocation strategies emphasise the benefits of the proposed approach. Although equal allocation provides uniform coverage and random allocation introduces stochastic exploration, neither strategy utilizes experimental resources as effectively as Thompson sampling when it comes to identifying top-performing strains under a limited budget.

Overall, the proposed telescopic approach provides a systematic and scalable framework for integrating strain screening with process-wide economic evaluation. This work highlights the importance of coupling adaptive mbDoE with system-level objectives to enable efficient decision-making in modern bioprocess development.

Several extensions can be built on this foundation to further enhance the applicability and impact of the proposed framework. For example, it can be expanded to incorporate multi-scale and multi-fidelity DoE, which would enable the integration of data from different reactor scales and varying levels of model fidelity. In this context, it will be important to explicitly account for scale-dependent effects, as the current study is limited to assuming homogeneous large-scale conditions and a perfectly specified model structure. Therefore, future work should address process-model mismatch and large-scale heterogeneities. This could be achieved by incorporating computationally efficient compartment models that couple fluid dynamics, mass transfer, and cellular kinetics, supported by scale-down experimental systems that generate data representative of large-scale heterogeneities. Beyond reactor allocation, the framework could be adapted to optimize reactor sampling strategies, such as allocating sampling frequency across strains and reactors while accounting for analytical costs and sample volume constraints. Additionally, model selection approaches could also be integrated to identify the most suitable kinetic representations during the experimental campaign. Finally, integration with automated high-throughput platforms could enable fully closed-loop strain screening. The general framework could also be extended to other decision-making problems in bioprocess development, such as media optimization or related DoE tasks.

## Author contributions

**Okyanus Yazgin:** Conceptualization, Formal analysis, Investigation, Methodology, Software, Validation, Visualization, Writing – original draft, Writing – review & editing. **Martin F. Luna:** Formal analysis, Validation, Writing – review & editing. **Peter Neubauer:** Supervision, Writing – review & editing. **Ernesto C. Martinez:** Conceptualization, Formal analysis, Methodology, Supervision, Writing – review & editing. **M. Nicolas Cruz Bournazou:** Conceptualization, Formal analysis, Methodology, Project administration, Supervision, Writing – review & editing.

## Acknowledgements

Okyanus Yazgin gratefully acknowledges the support of the European Union Scholarship Programme for the Turkish Cypriot community.

## Code availability

The complete code is available at https://git.tu-berlin.de/bvt-htbd/public/yazgin_2026_kpi_screening.

## Appendix A: Process-level effect of fermentation temperature on IRR

**Fig. A1.**
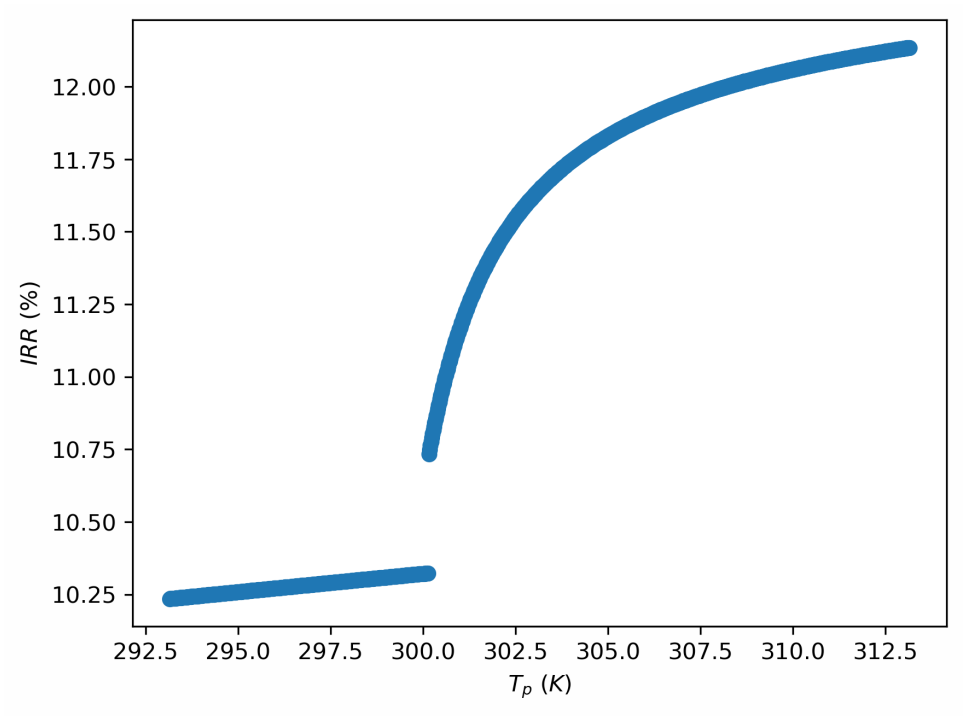
IRR as a function of fermentation temperature while the effect of temperature on fermentation kinetics was kept disabled. The discontinuity near 300 K results from the switch from chilled water to cooling water, while increasing the fermentation temperature reduces cooling requirements, leading to higher IRR values. These effects arise from process utility requirements represented in the integrated BioSTEAM process model rather than from changes in biomass growth or ethanol production. This example illustrates that process-level economic performance can exhibit temperature-dependent behaviour that cannot be inferred from reactor-level performance metrics alone.

## Appendix B: Yeast kinetic model parameters and equations

### Model equations

The model describes the (fed-)batch fermentation kinetics for ethanol production (30). The system state vector is:

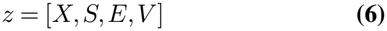

where *X* is the biomass concentration, *S* is the substrate concentration, *E* is the ethanol concentration, and *V* is the reactor volume.

The growth, ethanol and substrate rates are expressed as:

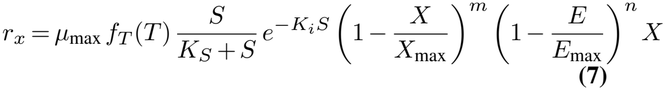

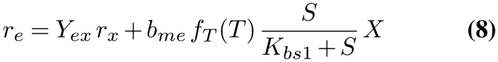

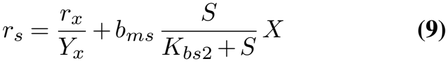

The mass balance equations are:

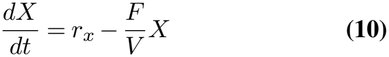

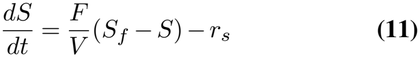

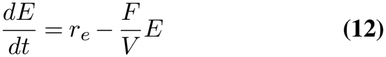

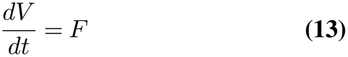

For batch operation, *F* = 0.

### Temperature dependence

The temperature-dependent activity factor *f*_*T*_ (*T*) accounts for the influence of temperature on growth and ethanol production. It is defined based on a normalized normal probability density function (PDF) such that *f*_*T*_ (*T*_opt_) = 1:

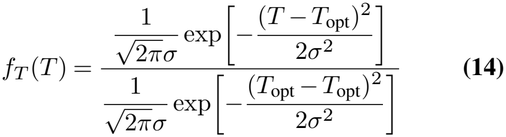

where *T*_opt_ = 35 + 273.15 K and *σ* = 5 K.

**Table B1.** Base model parameters.

| **Parameter** | **Description** | **Value** |
|---|---|---|
| *μ*<sub>max</sub> | Maximum specific growth rate (1/h) | 0.33 |
| *Y*<sub>*ex*</sub> | Ethanol yield based on cell growth (kg/kg) | 3.56 |
| *Y*<sub>*x*</sub> | Cell yield from substrate (kg/kg) | 0.091 |
| *b*<sub>*me*</sub> | Maintenance parameter (kg/(kg.h)) | 0.229 |
| *K*<sub>*s*</sub> | Substrate saturation constant (kg/m<sup>3</sup>) | 4.10 |
| *K*<sub>*bs*1</sub> | Saturation parameter (kg/m<sup>3</sup>) | 0.001 |
| *K*<sub>*bs*2</sub> | Saturation parameter (kg/m<sup>3</sup>) | 0.001 |
| *b*<sub>*ms*</sub> | Maintenance parameter (kg/(kg.h)) | 0.201 |
| *E*<sub>max</sub> | Ethanol inhibition limit (kg/m<sup>3</sup>) | 85.7 |
| *X*<sub>max</sub> | Biomass inhibition limit (kg/m<sup>3</sup>) | 56.2 |
| *K*<sub>*i*</sub> | Substrate inhibition parameter (m<sup>3</sup>/kg) | 0.002 |
| *m* | Empirical coefficient | 1.0 |
| *n* | Empirical coefficient | 1.5 |

**Parameter definitions and true values**.

## Appendix C: Individual results of the independent screening campaigns

**Table C1.**
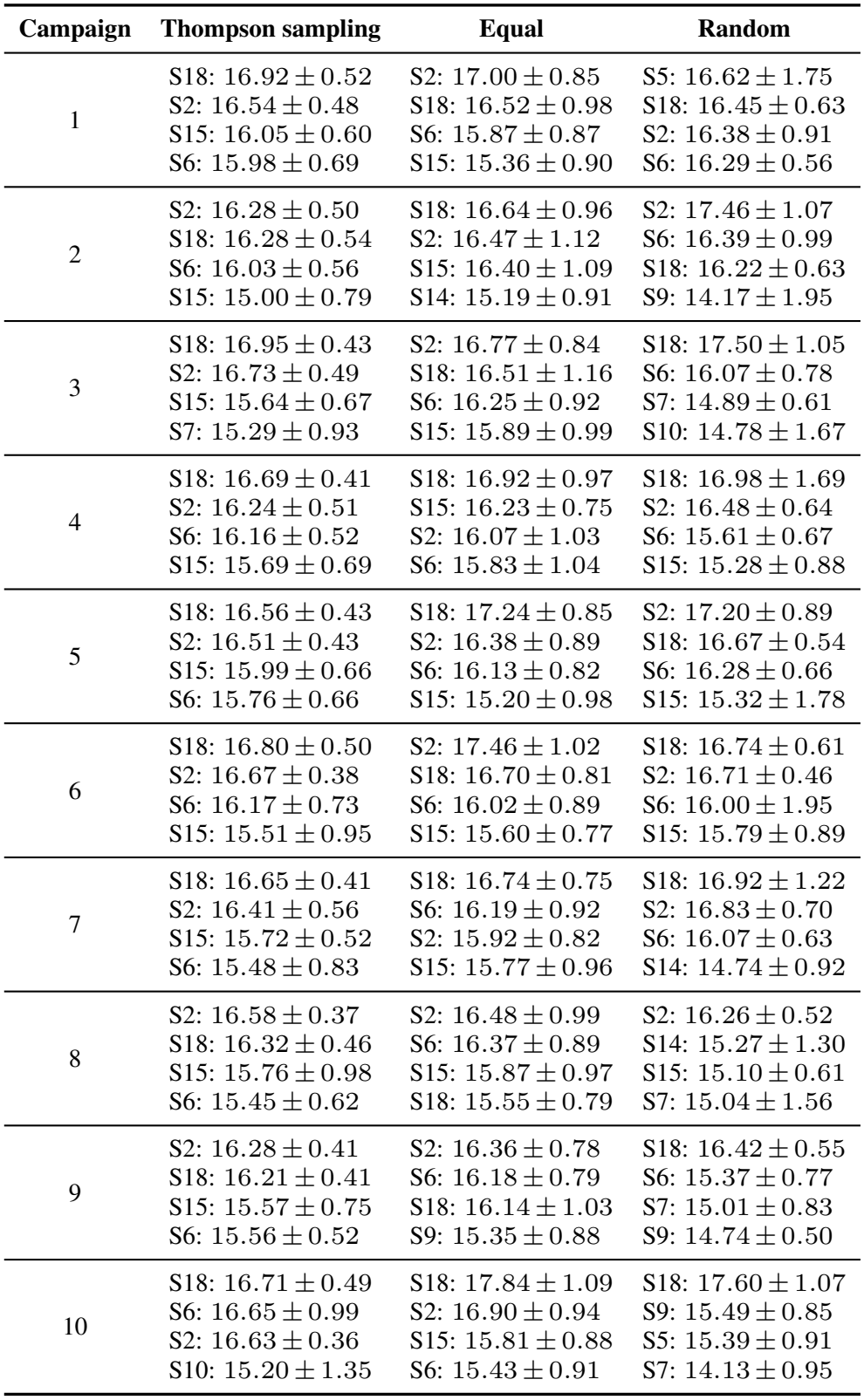
Top four predicted strains at the final iteration for each independent screening campaign using Thompson sampling, equal allocation, and random allocation strategies. Values are reported as predicted IRR *±*2*σ* (%).

| **Campaign** | **Thompson sampling** | **Equal** | **Random** |
|---|---|---|---|
| 1 | S18: 16.92 ± 0.52 | S2: 17.00 ± 0.85 | S5: 16.62 ± 1.75 |
|  | S2: 16.54 ± 0.48 | S18: 16.52 ± 0.98 | S18: 16.45 ± 0.63 |
|  | S15: 16.05 ± 0.60 | S6: 15.87 ± 0.87 | S2: 16.38 ± 0.91 |
|  | S6: 15.98 ± 0.69 | S15: 15.36 ± 0.90 | S6: 16.29 ± 0.56 |
| 2 | S2: 16.28 ± 0.50 | S18: 16.64 ± 0.96 | S2: 17.46 ± 1.07 |
|  | S18: 16.28 ± 0.54 | S2: 16.47 ± 1.12 | S6: 16.39 ± 0.99 |
|  | S6: 16.03 ± 0.56 | S15: 16.40 ± 1.09 | S18: 16.22 ± 0.63 |
|  | S15: 15.00 ± 0.79 | S14: 15.19 ± 0.91 | S9: 14.17 ± 1.95 |
| 3 | S18: 16.95 ± 0.43 | S2: 16.77 ± 0.84 | S18: 17.50 ± 1.05 |
|  | S2: 16.73 ± 0.49 | S18: 16.51 ± 1.16 | S6: 16.07 ± 0.78 |
|  | S15: 15.64 ± 0.67 | S6: 16.25 ± 0.92 | S7: 14.89 ± 0.61 |
|  | S7: 15.29 ± 0.93 | S15: 15.89 ± 0.99 | S10: 14.78 ± 1.67 |
| 4 | S18: 16.69 ± 0.41 | S18: 16.92 ± 0.97 | S18: 16.98 ± 1.69 |
|  | S2: 16.24 ± 0.51 | S15: 16.23 ± 0.75 | S2: 16.48 ± 0.64 |
|  | S6: 16.16 ± 0.52 | S2: 16.07 ± 1.03 | S6: 15.61 ± 0.67 |
|  | S15: 15.69 ± 0.69 | S6: 15.83 ± 1.04 | S15: 15.28 ± 0.88 |
| 5 | S18: 16.56 ± 0.43 | S18: 17.24 ± 0.85 | S2: 17.20 ± 0.89 |
|  | S2: 16.51 ± 0.43 | S2: 16.38 ± 0.89 | S18: 16.67 ± 0.54 |
|  | S15: 15.99 ± 0.66 | S6: 16.13 ± 0.82 | S6: 16.28 ± 0.66 |
|  | S6: 15.76 ± 0.66 | S15: 15.20 ± 0.98 | S15: 15.32 ± 1.78 |
| 6 | S18: 16.80 ± 0.50 | S2: 17.46 ± 1.02 | S18: 16.74 ± 0.61 |
|  | S2: 16.67 ± 0.38 | S18: 16.70 ± 0.81 | S2: 16.71 ± 0.46 |
|  | S6: 16.17 ± 0.73 | S6: 16.02 ± 0.89 | S6: 16.00 ± 1.95 |
|  | S15: 15.51 ± 0.95 | S15: 15.60 ± 0.77 | S15: 15.79 ± 0.89 |
| 7 | S18: 16.65 ± 0.41 | S18: 16.74 ± 0.75 | S18: 16.92 ± 1.22 |
|  | S2: 16.41 ± 0.56 | S6: 16.19 ± 0.92 | S2: 16.83 ± 0.70 |
|  | S15: 15.72 ± 0.52 | S2: 15.92 ± 0.82 | S6: 16.07 ± 0.63 |
|  | S6: 15.48 ± 0.83 | S15: 15.77 ± 0.96 | S14: 14.74 ± 0.92 |
| 8 | S2: 16.58 ± 0.37 | S2: 16.48 ± 0.99 | S2: 16.26 ± 0.52 |
|  | S18: 16.32 ± 0.46 | S6: 16.37 ± 0.89 | S14: 15.27 ± 1.30 |
|  | S15: 15.76 ± 0.98 | S15: 15.87 ± 0.97 | S15: 15.10 ± 0.61 |
|  | S6: 15.45 ± 0.62 | S18: 15.55 ± 0.79 | S7: 15.04 ± 1.56 |
| 9 | S2: 16.28 ± 0.41 | S2: 16.36 ± 0.78 | S18: 16.42 ± 0.55 |
|  | S18: 16.21 ± 0.41 | S6: 16.18 ± 0.79 | S6: 15.37 ± 0.77 |
|  | S15: 15.57 ± 0.75 | S18: 16.14 ± 1.03 | S7: 15.01 ± 0.83 |
|  | S6: 15.56 ± 0.52 | S9: 15.35 ± 0.88 | S9: 14.74 ± 0.50 |
| 10 | S18: 16.71 ± 0.49 | S18: 17.84 ± 1.09 | S18: 17.60 ± 1.07 |
|  | S6: 16.65 ± 0.99 | S2: 16.90 ± 0.94 | S9: 15.49 ± 0.85 |
|  | S2: 16.63 ± 0.36 | S15: 15.81 ± 0.88 | S5: 15.39 ± 0.91 |
|  | S10: 15.20 ± 1.35 | S6: 15.43 ± 0.91 | S7: 14.13 ± 0.95 |

